# Quantifying the impact of gene-environment interactions on the generalizability of polygenic scores

**DOI:** 10.64898/2026.12.17.774997

**Authors:** Clara E. DiVincenzo, Jazlyn A. Mooney, Arun Durvasula, Roshni A. Patel

## Abstract

Increasingly, human geneticists are moving towards a quantitative understanding of the factors shaping the generalizability of polygenic scores (PGS), including the roles of allele frequency and linkage disequilibrium (LD) differentiation. Yet, we still lack a quantitative understanding of the role played by gene-environment interactions. Here, we develop a generative statistical model of gene-environment interactions for two populations. Analyzing this model, we generate expectations for the impact of unmodeled gene-environment interactions on GWAS summary statistics, and consequently, on PGS generalizability between cohorts with different environmental exposures. We pair our analytical work with simulations of complex traits to characterize how trait architecture and demographic history modify the impact of gene-environment interactions on downstream analyses. Finally, we use data on environmental exposures from the UK Biobank to predict how gene-environment interactions impact PGS in empirical cohorts. Taken together, our results suggest modeling gene-environment interactions will have the greatest impact on PGS generalizability when the mean environment differs between cohorts by 1 or more standard deviations.

## Introduction

Over the last decade, theoretical and empirical work has demonstrated that polygenic scores (PGS) have poor generalizability—that is, they have diminished accuracy outside the PGS discovery cohort (Ding *et al*., 2023; Martin *et al*., 2017, 2019; Mostafavi *et al*., 2020). In human genetics, PGS were initially constructed by pruning significant SNPs identified in genome-wide association studies (GWAS) to predict individual-level genetic values (Ripke *et al*., 2014). Recently, more sophisticated methods have been developed, but generalizability of these predictions remains a concern (Kelemen *et al*., 2025; Ruan *et al*., 2022; Zheng *et al*., 2024).

In the hopes of developing methodological solutions, multiple groups have sought to establish explanations for the poor generalizability of PGS. Early work focused on the role that allele frequency and linkage disequilibrium (LD) differences play, establishing quantitative, theoretical predictions of their joint contributions (Wang *et al*., 2020; Yair and Coop, 2022). More recently, work by Wang *et al*. (2026) empirically demonstrated that PGS generalizability is only weakly predicted by genetic distance, motivating a broader investigation of the underlying causes.

One key factor to consider is the environment: recent empirical work has demonstrated that modeling the environment can improve PGS generalizability for certain trait-environment pairs (Fonseca *et al*., 2026; Hysong *et al*., 2026; Jayasinghe *et al*., 2025; Nagpal and Gibson, 2026). These findings are consistent with evidence that gene-environment interactions influence complex traits (Boye *et al*., 2024; Durvasula and Price, 2025; Herrera-Luis *et al*., 2024; Liu *et al*., 2026; Miao *et al*., 2025; Namba *et al*., 2026; Ning and Zhou, 2026; Robinson *et al*., 2017; Wang *et al*., 2019; Westerman *et al*., 2022), and that environmental exposures can differ among and within cohorts (Fry *et al*., 2017; Mostafavi *et al*., 2020). One source of this environmental heterogeneity is the unequal distribution of the social conditions and resources that shape health outcomes (often termed social determinants of health, SDOH). Epidemiological research has documented differences in SDOH across multiple, intersecting social dimensions, including ethnicity, gender and sexuality, citizenship status, occupation, socioeconomic position, and geographic location (National Academies of Sciences *et al*., 2017). Thus, differences in environment between GWAS discovery cohorts and downstream PGS applications could potentially arise from existing biases in dataset recruitment and representation (Mills and Rahal, 2019; Fry *et al*., 2017).

Despite a growing consensus around the importance of the environment (Mostafavi *et al*., 2020; Wang *et al*., 2026; Durvasula and Price, 2025), the extent to which gene-environment interactions impact the generalizability of PGS remains poorly understood. Given that most studies are underpowered to detect individual interactions, researchers have developed variance component methods for quantifying the variance that gene-environment interactions contribute to complex traits (Dahl *et al*., 2020; Kerin and Marchini, 2020; Pazokitoroudi *et al*., 2024). However, understanding the implications of gene-environment interactions for PGS generalizability requires connecting these observations to differences in environmental distributions across cohorts.

In a parallel line of work, many studies have instead sought to compare effect sizes between two ancestries and identify how these differences might propagate to PGS generalizability (Hou *et al*., 2023; Hu *et al*., 2025; Patel *et al*., 2022). Implicitly, this line of work uses ancestry as a proxy for genetic or environmental variation, and hopes to identify epistatic or gene-environment interactions that are correlated with ancestry. While this approach has been successful for answering some questions, we note that there is growing appreciation for the way in which discrete ancestry categories can obscure meaningful biology (National Academies of Sciences, Engineering, and Medicine, 2023; Lewis *et al*., 2022). Thus, using broad, continental-level ancestry categories as a proxy for genetic or environmental variation is a potentially noisy approach for detecting epistatic or gene-environment interactions. Moreover, these existing approaches have largely been designed for specific ancestries or admixed individuals, meaning they do not generalize to characterizing PGS generalizability across environments broadly.

Recently, Aw *et al*. (2025) developed a quantitative model of epistatic (gene-gene) interactions to analyze their impact on PGS generalizability. They found that although epistatic interactions could produce highly similar average causal effects across ancestry groups, their cumulative effects could nevertheless have a potentially appreciable impact on PGS generalizability. Building similar, quantitative intuition for gene-environment interactions is essential for understanding their effect on statistical genetics analyses of complex traits.

Here, we introduce a general framework for lower-bounding the contribution of gene–environment interactions to PGS generalizability as a function of trait architecture. Analyzing a statistical genetic model of gene-environment interactions, we quantify how gene-environment interactions impact genetic correlation between cohorts, and the resulting implications for PGS accuracy. Using empirical measurements of environmental exposures in the UK Biobank, we predict the impact of unmodeled interactions on PGS generalizability for multiple traits, and across multiple environments. We find that for traits with large additive heritability and small interaction heritability, the impact of unmodeled interactions on PGS generalizability is likely negligible. However, when gene-environment interactions explain a large (*>* 5%) fraction of trait variance, differences in the mean environment between cohorts will reduce PGS generalizability.

## Results

### Overview of model

Following others (Dahl *et al*., 2020; Kerin and Marchini, 2020; Pazokitoroudi *et al*., 2024), we considered a polygenic model of gene-environment interactions. We modeled the phenotype *y* of an individual *i* as

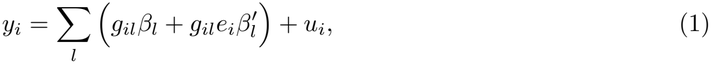

where *g*_*il*_ is the genotype at the *l*th variant, *β*_*l*_ is the additive effect of the *l*th variant on the phenotype, *e*_*i*_ is the focal environment of the individual, *β*^*′*^_*l*_ is the gene-by-environment interaction effect of the *l*th variant, and *u*_*i*_ is an additional unmodeled environmental component that does not interact with the genotype. To differentiate *u* from *e*, we will henceforth refer to it as noise, but we emphasize that it represents an environmental contribution to phenotypic variation rather than measurement error or random effects. We assumed that individual genotypes and environments are independent, and genotypes are centered, but not scaled. Centering genotypes corresponds to an assumption that different cohorts have different intercepts without changing the interpretation of causal effect sizes (Aw *et al*., 2025; Hou *et al*., 2023). We further assumed that *u* has a mean of 0, is independent of genotype and the focal environment, and is independently and identically distributed across individuals.

We first considered how gene-environment interactions affect GWAS estimates of variant effects. Specifically, we considered how the marginal additive effect size estimate 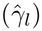is a function of both the strength of gene-environment interactions and the distribution of the environment. The expectation and variance of 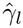are:

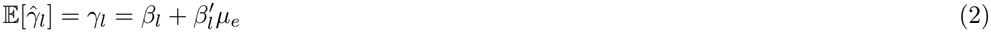

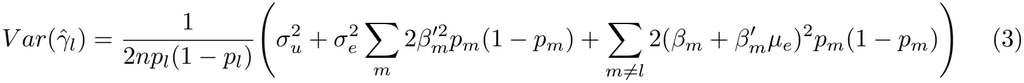

where *n* is the GWAS sample size, *µ*_*e*_ is the mean environment in the cohort, 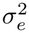 is the variance of the environment, 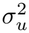 is the variance of the noise, and *p*_*m*_ is the cohort allele frequency of the *m*th causal variant (Supplement 1.2). Consistent with previous observations and the premise that human biological processes are universal (Hou *et al*., 2023; National Academies of Sciences, Engineering, and Medicine, 2023), we assumed that the additive effects *β*_*l*_ and the interaction effects 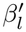 are shared across all individuals. Thus, between-group differences in true marginal effect sizes, *γ*_*l*_, strictly manifest through differences in mean environment, while differences in estimated marginal effect sizes, 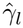, can be impacted by additional factors, such as the allele frequency and sample size.

### Gene-environment interactions decrease genetic correlation between cohorts

To better understand how gene-environment interactions affect the marginal effect sizes of variants, we next characterized their impact on genetic correlation. The genetic correlation statistic can be thought of as the correlation between true marginal effect sizes estimated from two different contexts. In other words, as the sample size approaches infinity, the correlation between variant effect sizes obtained from contexts *j* and *k* converges to their genetic correlation: 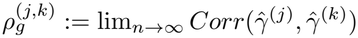. Genetic correlation can be estimated using LD Score Regression and other methods, and was initially used to examine pleiotropy by comparing effect sizes across different traits (Bulik-Sullivan *et al*., 2015; Lee *et al*., 2012). More recently, genetic correlation has also been applied to effect sizes estimated from different cohorts or ancestries (Brown *et al*., 2016; Galinsky *et al*., 2019; Hou *et al*., 2023; Shi *et al*., 2021). In such comparisons, because the true causal effects are assumed to be shared, *ρ*_*g*_ *<* 1 implies that additive genetic effects are modified by gene-by-gene or gene-by-environment interactions (though noisy or biased estimation of 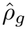 could also generate values less than 1).

To characterize the impact of gene-environment interactions on genetic correlation, we first derived the infinite-sample limit (*n* → ∞) of the correlation between marginal effect sizes estimated from two different cohorts. To do so, we assume that effect sizes are independent of allele frequencies; see the Discussion for a brief description of how this assumption essentially lower-bounds the impact of gene-environment interactions on genetic correlation. We find that genetic correlation is a function of the additive genetic heritability, the interaction heritability, and the mean environment in both cohorts (Supplement 1.3):

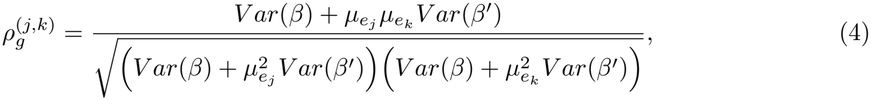

where 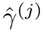 and 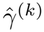 represent the vectors of marginal effect sizes estimated from cohort *j* and *k*. Accordingly, *Var*(*β*) and *Var*(*β*^*′*^) are the variance of additive and interaction effects across all causal genetic variants. To understand how genetic correlation is shaped by trait architecture and environment, we alternated between fixing the total heritability at 0.3 or the proportion of interaction heritability at 10%, and varying the remaining parameters.

We find that genetic correlation decreases non-linearly as the difference in the mean environment in both cohorts increases (Figure 1A). As implied by our derivation, the genetic correlation does not depend on the environmental variance in either cohort, or any potential differences between them. Perhaps counterintuitively, we also find that the genetic correlation does not depend directly on the additive genetic heritability, when the proportion of heritability due to gene-environment interactions is fixed (Figure 1A). However, the genetic correlation *does* depend on the proportion of heritability due to gene-environment interactions, and as this parameter increases, the rate of the decrease in genetic correlation becomes stronger (Figure 1D).

**Figure 1:**
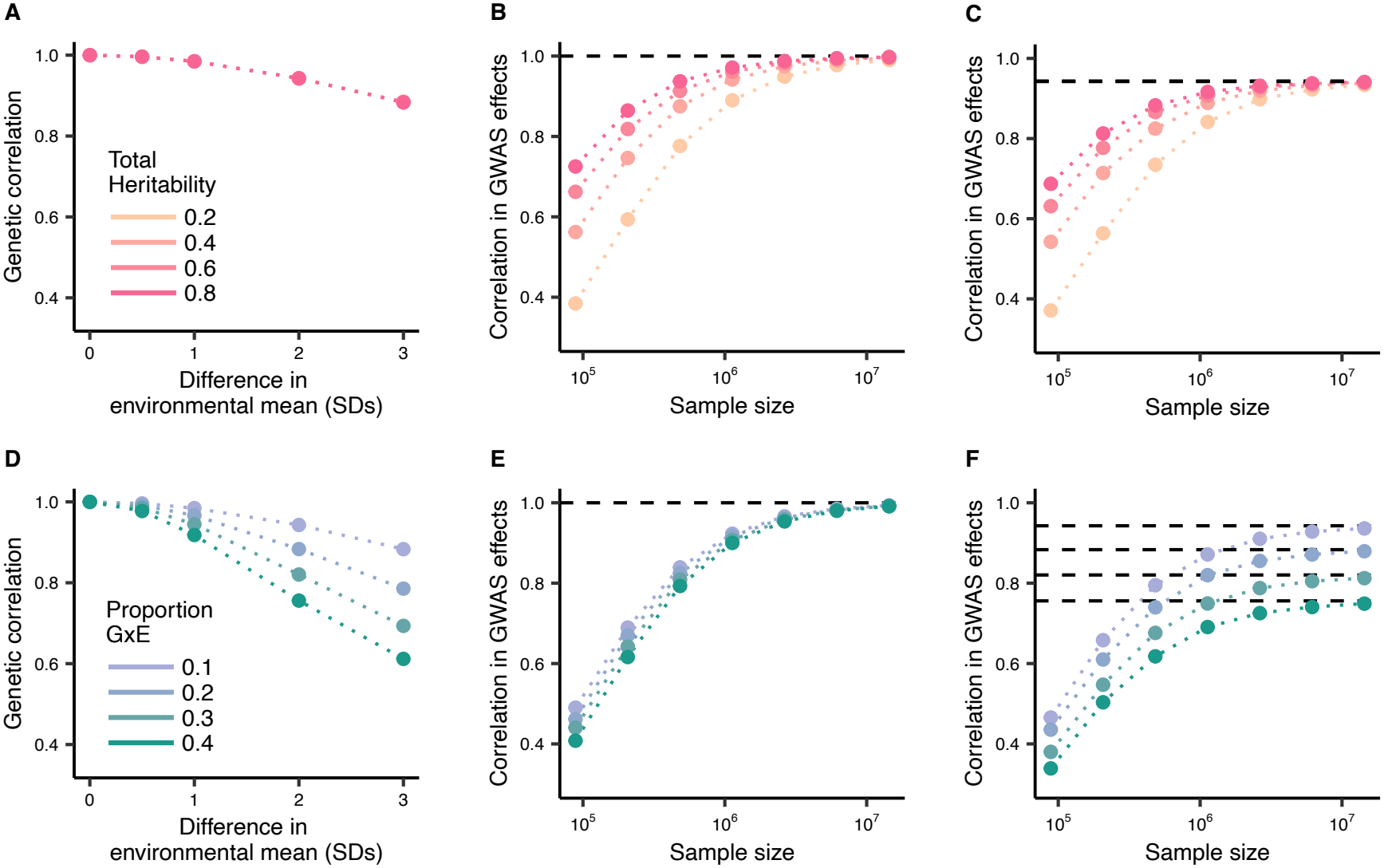
Correlation in marginal effect sizes under gene-environment interactions. Simulated correlation between marginal effect sizes estimated from two cohorts, as a function of total trait heritability (**A-C**) and the proportion of gene-environment interaction heritability (**D-F**). Panels **A** and **D** correspond to genetic correlation (or infinite-sample correlation between marginal effect sizes). Panels **B** and **E** are simulated with no difference in mean environment, and panels **C** and **F** are simulated with a difference in mean environment of 2 standard deviations.

We next sought to understand how gene-environment interactions impact finite-sample correlations. Genetic correlation, or infinite-sample correlation, is useful for broadly understanding the properties of different traits and cohorts, but characterizing finite-sample correlations has practical utility for polygenic score generalizability and other applications. To characterize finite-sample correlation, we conducted population genetic simulations using stdpopsim (Adrion *et al*., 2020; Gutenkunst *et al*., 2009; Lauterbur *et al*., 2023). We were primarily interested in understanding how genetic correlation is impacted by environmental differentiation, and sought to limit the effect of genetic differentiation. Thus, we sampled two non-overlapping cohorts from one randomly mating population and simulated their environments under two different regimes: (1) no difference in mean environment, and (2) a difference of 2 standard deviations. In both cohorts, we simulated marginal effect sizes at 10,000 causal variants and computed the correlation between them across a range of sample sizes (see Methods).

At finite sample sizes, the observed correlation between estimated marginal effect sizes is attenuated by sampling noise. We find that both the additive heritability of the trait and the proportion of heritability attributable to gene-environment interactions impact the rate at which the finite-sample correlation converges to the genetic correlation. Traits with larger additive heritability converge much more quickly due to the increased genetic signal in the phenotype. Conversely, for traits with lower additive heritability, the correlation in marginal effect sizes is significantly below the infinite-sample limit for many realistic sample sizes in human genetics (Figure 1B-C). The role of interaction heritability is more complex: when there is no difference in mean environment between cohorts, the rate of convergence to the genetic correlation increases as the proportion of heritability attributable to interactions decreases (Figure 1E), but this relationship changes when the mean environment differs (Figure 1F).

Given that genetic correlation does not necessarily capture the magnitude of differences in marginal effect sizes, we also considered how the mean squared difference between estimated marginal effect sizes, 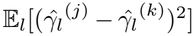, varies with gene-environment interactions (Supplement 1.4). At sample sizes between 10^5^ and 10^6^, the squared per-variant differences generally range from 1 × 10^−4^ to 3 × 10^−4^. For context, the variance of the true marginal effect sizes is approximately 1 × 10^−4^. Similar to genetic correlation, the mean squared difference is strongly dependent on sample size, with smaller sample sizes resulting in noisier estimation and a greater magnitude of difference. However, in contrast to genetic correlation, the mean squared difference depends on both the magnitude and the proportion of heritability attributable to gene–environment interactions.

Taken together, our results suggest that gene-environment interactions could substantially impact cross-cohort genetic correlations and act primarily via differences in the environmental mean, rather than the environmental variance.

### Gene-environment interactions can decrease PGS generalizability

We next sought to understand how differences in marginal effect sizes of variants propagate to PGS generalizability. Poor generalizability has multiple causes, including differences in linkage disequilibrium (LD) structure and causal variant allele frequencies. Here, we focused on isolating the contribution of gene–environment interactions, independent from other causes, to establish a lower bound on their impact on PGS generalizability. To isolate the effect of gene-environment interactions, we assumed that causal variants are known and are segregating in all cohorts, thereby minimizing the impacts of allele frequency or LD differentiation. We defined PGS accuracy as the correlation between the PGS and the phenotype and derived an expression for the accuracy of a PGS constructed by summing the marginal effect sizes of all causal variants, estimated from a designated discovery cohort: 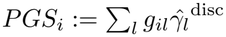 (Supplement 1.5). We defined PGS generalizability as the PGS accuracy in an out-of-sample test cohort, relative to the discovery cohort in which the PGS was constructed. Echoing our results on genetic correlation, we find that PGS generalizability can be substantially impacted by gene-environment interactions (Figure S2A,C). This is particularly true if there exist sufficiently large (*>* 1 standard deviation) differences in mean environment between the discovery and test cohorts. In contrast to our results on genetic correlation, PGS generalizability depends on the magnitude of heritability attributable to interactions, rather than the proportion: conditional on the proportion of interaction heritability, traits with larger total heritability will experience a greater reduction in PGS generalizability (Figure S2A). We also find that differences in environmental variance between the discovery and test cohorts can impact PGS generalizability, though the variance plays a relatively minimal role compared to the mean (Figure S2B,D). However, we note that as the difference in environmental variance between groups increases, the impact of the mean on PGS generalizability also increases (Figure S3A-B).

Thus far, our results focused on the role of environmental differentiation by simulating cohorts as subsets of a single randomly mating population. However, in empirical settings, cohorts that differ in environmental exposures may also exhibit some degree of genetic differentiation. To investigate how genetic differentiation between discovery and test cohorts influences our results, we next simulated a population split. Specifically, we simulated two populations with constant population sizes and no migration following the split, varying the split time from 500 to 4,000 generations. This produced *F*_*st*_ values ranging from 0.01 to 0.09, consistent with the levels of genetic differentiation observed among human populations (Bhatia *et al*., 2013). We simulated genotypes and phenotypes for a trait with a heritability of 0.3, where 10% of the variance is attributable to gene-environment interactions. We then constructed the PGS by estimating marginal effect sizes from the discovery cohort under the standard additive genetic model *y*_*i*_ ∼ *g*_*il*_*γ*_*l*_.

We found that in the absence of any environmental differentiation, both the discovery cohort (black line) and the test cohort (individual points) converged to the same accuracy as sample sizes increased, irrespective of the *F*_*st*_ between the discovery and test cohort (Figure 2A). In contrast, at intermediate sample sizes of 100,000 individuals, we find that *F*_*st*_ has a modest impact on PGS generalizability, with relative PGS accuracy increasing as *F*_*st*_ decreases. This effect remains relatively consistent as environmental distributions become increasingly different between the discovery and test cohorts (Figure 2B-C). Collectively, these results suggest that genetic differentiation between the discovery and test cohort becomes less consequential as sample sizes increase and GWAS estimation noise decreases, such that the effect of gene-environment interactions on PGS generalizability is instead driven by environmental differentiation.

**Figure 2:**
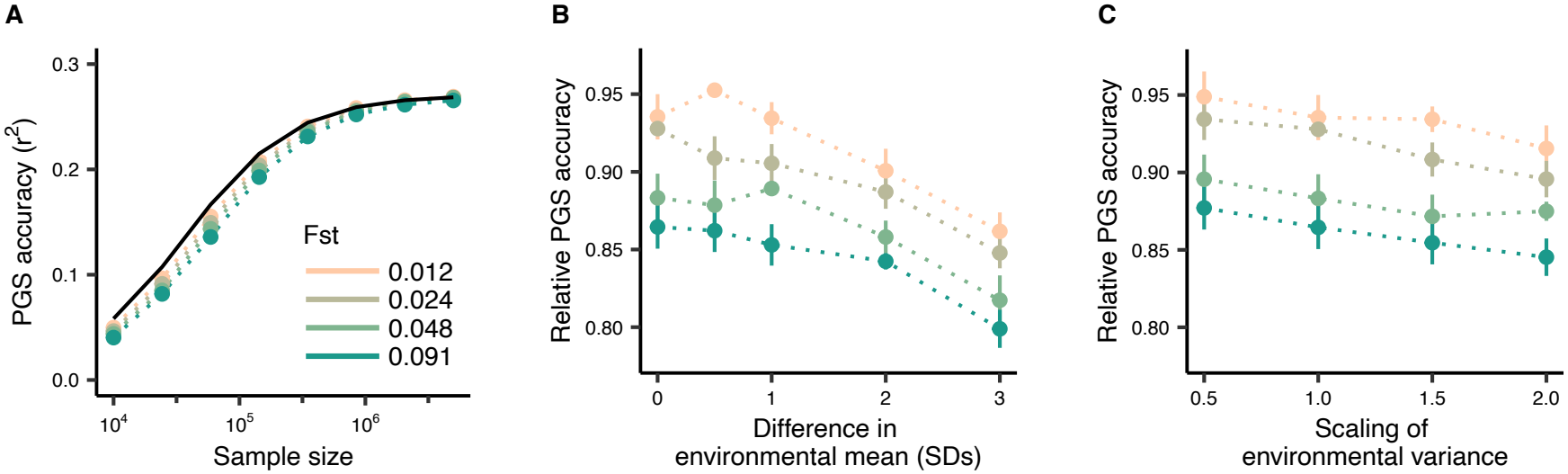
Impact of gene-environment interactions on PGS generalizability as a function of Fst. Simulated PGS accuracy for a trait with a heritability of 0.3 where 10% of variance is attributable to gene-environment interactions. **A** PGS accuracy simulated with no difference in mean or variance of environment. Black line corresponds to the discovery cohort and points correspond to the test cohort, reporting mean ± 2 standard errors across 20 simulations. **B-C** PGS accuracy in non-discovery cohort, relative to accuracy in discovery cohort, as a function of differences in the environmental mean and scaling of the environmental variance. Points correspond to mean ± 2 standard errors across 100 simulations.

### Empirical analysis of gene-environment interactions in the UK Biobank

Lastly, we investigated the extent to which unmodeled gene-environment interactions might reduce PGS generalizability in empirical data. Our theoretical results suggest that this effect depends primarily on differences in mean environmental exposures between groups and, to a lesser extent, on differences in environmental variance. We therefore used empirical data on environmental exposures from the UK Biobank to assess whether the degree of environmental heterogeneity is sufficient to meaningfully affect PGS generalizability within this dataset.

To investigate PGS generalizability in an empirical setting, we first identified groups that could plausibly differ in their environmental distributions. As discussed in the Introduction, environmental heterogeneity is pervasive across social groups, in part due to the unequal distribution of social determinants of health (SDOH). Here, we focused on differences in environmental exposures across groups defined by participants’ self-reported ethnicity. Ethnicity is a sociopolitical system of grouping individuals and is often considered in genetic epidemiology, particularly in the context of health disparities (Martin *et al*., 2019; National Academies of Sciences, Engineering, and Medicine, 2023).

Importantly, ethnicity is not itself a mechanism through which gene–environment interactions influence PGS generalizability. Rather, we sought to determine whether differences in environmental exposures between groups, potentially arising from the unequal distribution of social determinants of health, are sufficiently large to meaningfully affect PGS generalizability between those groups. On the other hand, if environmental distributions are similar across groups, PGS generalizability will not be impacted, even in the presence of extensive gene-environment interactions. For our analysis, we considered four groups of individuals based on their self-reported ethnicity: White; Chinese; Black or Black British (which we henceforth refer to as “Black British”); and Asian or Asian British (which we henceforth refer to as “Asian British”). These categories reflect a UK-specific classification of ethnicity, whose taxonomy and terminology are shaped by the social and institutional context in which it was developed.

We first studied GxSmoking interactions, which have been previously characterized in the UK Biobank (Pazokitoroudi *et al*., 2024). To broadly characterize how GxSmoking interactions impact complex traits, we selected five traits that span a range of additive and interaction heritabilities, and all of which have been shown to exhibit GxSmoking effects (Pazokitoroudi *et al*., 2024). To simulate phenotypes, we sampled empirical genotypes and environments from each group, and we used empirical estimates of additive and interaction heritability to simulate causal effects. Given that the majority of GWAS performed in the UK Biobank are conducted within self-reported White individuals (Mills and Rahal, 2019), we simulated a held-out set of these individuals for use as the PGS discovery cohort. We then computed the accuracy of the resulting PGS in each group using *r*^2^, the squared correlation between the PGS and the true phenotype. As before, this approach enables us to isolate the impact of gene-environment interactions on PGS generalizability without risking confounding from other sources of poor generalizability, such as allele frequency differences or LD differences. In contrast to our earlier analyses, this approach moves beyond broadly understanding factors that impact generalizability towards realistic, quantitative predictions by incorporating empirical heterogeneity and non-Gaussian environments.

Our choice to study GxSmoking interactions was motivated by the observed heterogeneity in smoking exposure across groups, which raised the possibility that GxSmoking interactions could influence PGS generalizability. Mean pack years of smoking differs across groups, ranging from 2.09 in self-reported Chinese individuals to 7.25 in self-reported White individuals (Figure 3A; Table S1). The standard deviation of the smoking variable also differs between groups, and is approximately 2-fold larger among self-reported White individuals relative to other groups (Table S1). Nevertheless, the distribution of pack years of smoking overlaps substantially across the four groups, demonstrating considerable within-group variation (Figure 3A). Thus, self-reported ethnicity captures some group-level differences in the mean and variance of smoking, but does not partition individuals into discrete environmental distributions (Lewontin, 1972). Simulating from these empirical distributions, we find that despite the heterogeneity in smoking across groups, PGS *r*^2^ is highly similar between the discovery and test cohorts (Figure S4). Moreover, this is true regardless of the extent to which the trait is impacted by gene-environment interactions, with the proportion of GxSmoking heritability ranging from 1.2% for height to 25.2% for alcohol intake frequency.

**Figure 3:**
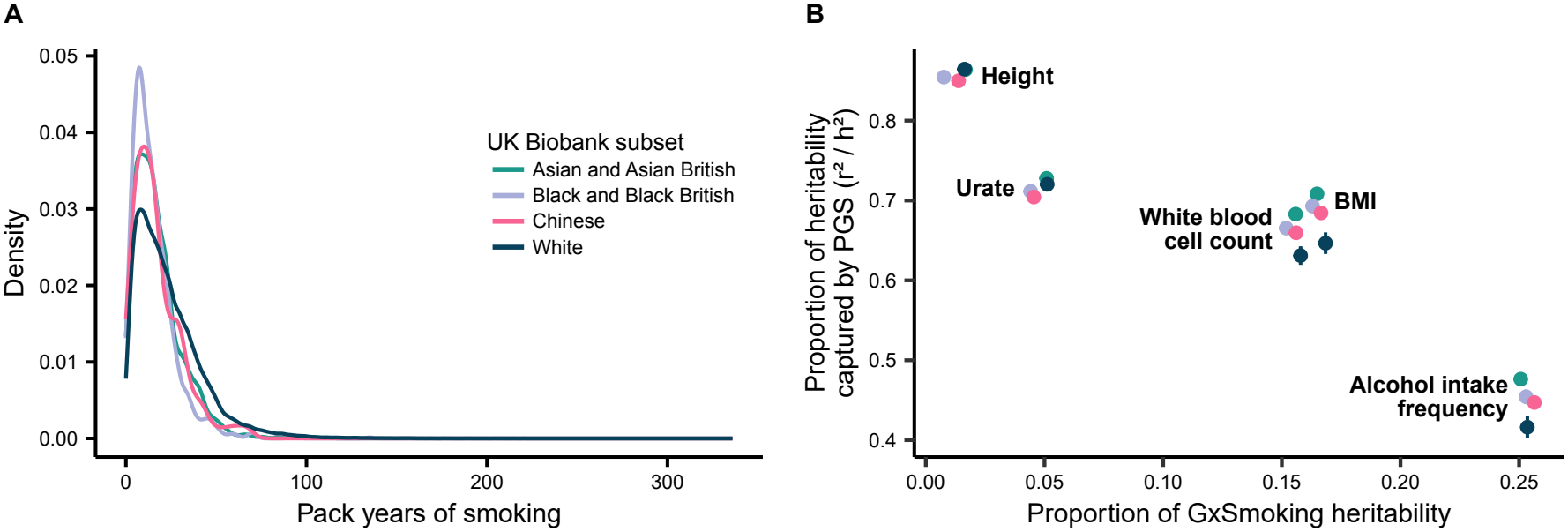
Predicted contribution of gene-by-smoking interactions to PGS accuracy. **A** Distribution of pack years of smoking in the UK Biobank, among four groups defined based on self-reported ethnicity. **B** Simulated PGS accuracy normalized by the heritability in each group. Points correspond to mean ± 2 standard errors across 100 simulations.

To enable a fairer comparison of PGS across groups, we additionally evaluated PGS accuracy by normalizing PGS *r*^2^ by the total heritability within each group. Measuring PGS accuracy with *r*^2^ can obscure the fact that the theoretical maximum *r*^2^ will differ between groups when heritability differs, and both additive and interaction heritabilities will differ between groups due to differences in the frequencies of causal variants and the distribution of the environmental variable. Thus, in addition to considering the raw *r*^2^, we also considered the proportion of heritable variance that was captured by the PGS,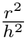, where *h*^2^ is the sum of additive and interaction heritability. Using this normalized measure of PGS accuracy, we still find that accuracy among the discovery cohort tends to be lower or on par with other groups (Figure 3B).

These results suggest that GxSmoking interactions contribute little to PGS generalizability for the traits profiled here, illustrating the complex relationship between unmodeled gene-environment interactions and PGS generalizability. All things being equal, we would expect the PGS to have higher accuracy within the discovery cohort, where the correlation between the estimated marginal effect sizes and the true marginal effect sizes is highest. Yet, the variance of smoking is also higher within the discovery cohort, which has the effect of decreasing PGS accuracy within this group (Figure S2B,D). These two phenomena work in opposite directions, such that PGS accuracy within the discovery cohort tends to be lower or on par with other groups.

Finally, we sought to extend the predictive modeling in Figure 3 to environments that are known to influence complex traits (Krismanuel, 2025; Ning and Zhou, 2026; Parnell *et al*., 2014), but which have not been profiled in existing studies on polygenic, genome-wide gene-environment interactions.

Specifically, we considered three environments that vary in their degree of differentiation among groups defined by self-reported ethnicity in the UK Biobank. For example, mean vigorous physical activity is similar across groups, while mean exposure to nitrogen dioxide, a pollutant, differs across groups and is highest in the group of self-reported Black British individuals (Figure 4A-C). As before, we simulated phenotypes by sampling genotypes and environments from their empirical distributions. For each environment, we then analyzed PGS generalizability for a trait with a heritability of 0.3, as a function of the proportion of variance attributable to gene-environment interactions.

**Figure 4:**
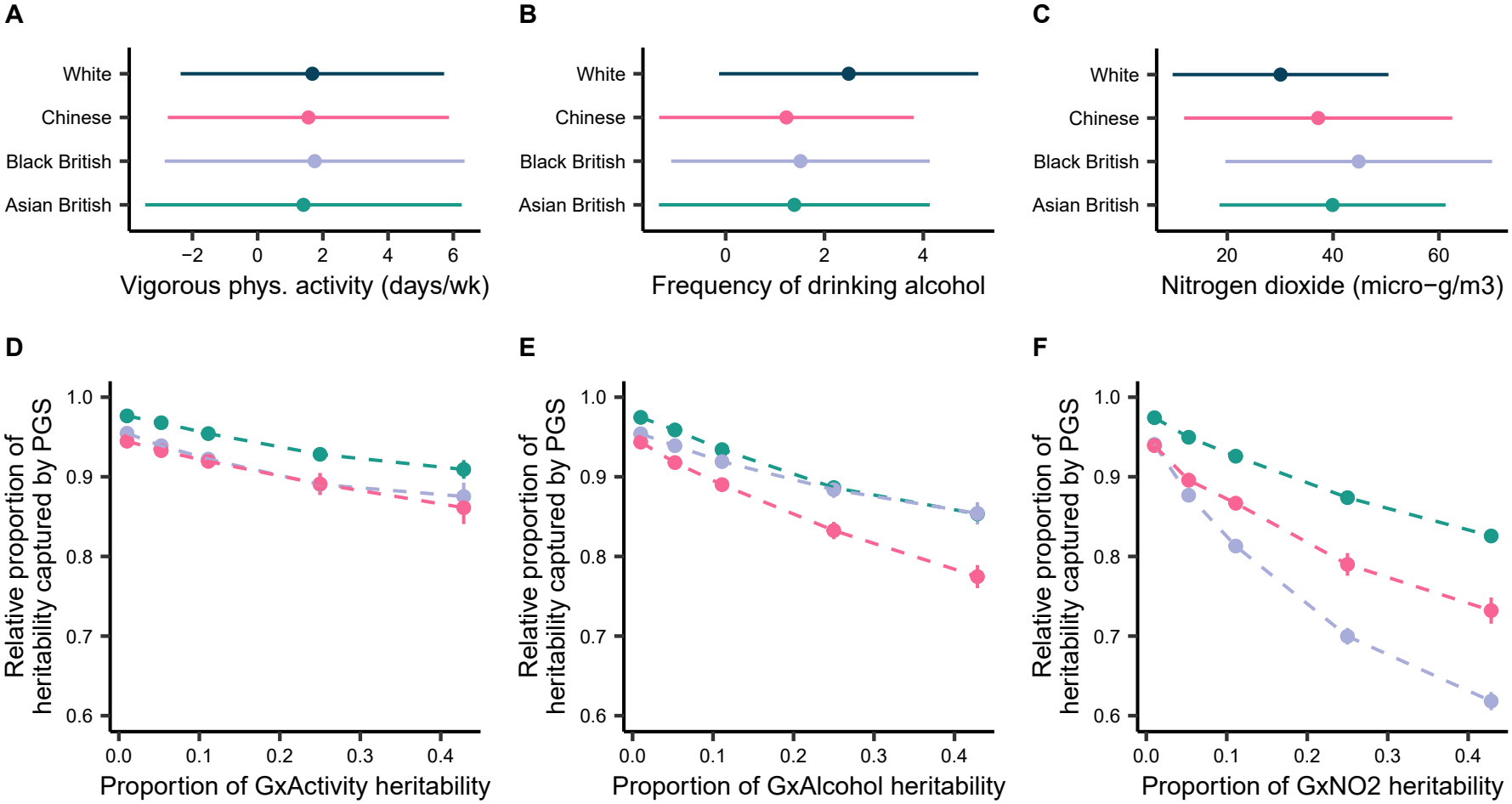
Predicted contribution of gene-environment interactions to PGS generalizability. **A-C** Mean ± 2 standard deviations for three social-environmental variables across four groups in the UK Biobank. **D-F** Proportion of heritability captured by the simulated PGS, relative to the discovery cohort, as a function of the proportion of heritability attributable to gene-environment interactions. The simulated PGS was constructed using effect size estimates obtained from a held-out group of self-reported White individuals, and the trait was simulated to have a heritability of 0.3 within this group. Points correspond to mean ± 2 standard errors across 100 simulations.

To assess PGS generalizability, we computed the ratio of normalized PGS accuracy in each test cohort, *relative to* the PGS discovery cohort. For all three traits, we find that unmodeled gene-environment interactions reduce PGS generalizability and that the relative PGS accuracy is less than 1 for all groups (Figure 4D-F). Further, PGS generalizability decreases as the difference in mean environmental exposure between each test cohort and the PGS cohort increases. Crucially, this relationship depends on these groups having similar environmental variances. As illustrated for smoking in Figure 3C, differences in environmental variance can counteract or even reverse this trend, such that cohorts with larger differences in mean environments do not necessarily exhibit lower relative PGS accuracy.

## Discussion

The field of human genetics is moving towards an increasingly quantitative understanding of how PGS generalizability is impacted by allele frequency and linkage disequilibrium differentiation (Ding *et al*., 2023; Wang *et al*., 2020; Yair and Coop, 2022). Here, we analyze a statistical genetic model to extend this understanding to gene-environment interactions. We quantify the impact of unmodeled gene-environment interactions on GWAS summary statistics and examine the resulting implications for PGS generalizability between groups with different environmental distributions.

In doing so, our results offer a framework for interpreting the growing number of empirical studies incorporating gene-environment interactions into PGS models (Fonseca *et al*., 2026; Hysong *et al*., 2026; Jayasinghe *et al*., 2025; Nagpal and Gibson, 2026). For example, a study of GxSex, GxAge, and GxStatin interactions in the UK Biobank found that modeling gene-environment interactions improved prediction accuracy within each group considered but, perhaps surprisingly, had marginal improvement on generalizability across groups (Fonseca *et al*., 2026). Our framework provides a potential explanation for these findings: gene-environment interactions are expected to improve generalizability only when the mean environmental exposure differs across groups. Moreover, even in such cases, generalizability gains can be attenuated or eliminated by differences in environmental variance, as illustrated in Figure 3. Thus, in the context of the results obtained by Fonseca *et al*. (2026), it is possible that either the distribution of sex, age, and statin usage are sufficiently similar across groups in the UK Biobank that modeling these interactions offers little benefit for generalizability, or alternatively, that environmental variance is greater in the PGS discovery cohort, offsetting potential gains.

More broadly, our results provide insight into the consequences of omitting interactions from genetic models and the benefits of incorporating them. Without modeling gene-environment interactions, traditional GWAS can be understood as estimating the average effect of a genetic variant across all environments present in a particular cohort (Veller *et al*., 2024). If the research objective is to estimate the average effect of a genetic variant in a particular cohort, or to use that average effect to predict trait phenotypes in the same cohort, unmodeled gene-environment interactions likely have an acceptable impact on GWAS and PGS accuracy. For example, for height, a trait with large additive heritability and low interaction heritability, unmodeled GxSmoking interactions resulted in PGS capturing 86.5% of total heritable variance on average.

However, when the objective is to predict trait phenotypes across multiple cohorts, gene-environment interactions potentially become more consequential. Our results suggest that their impact on PGS generalizability depends primarily on two factors: the extent to which gene-environment interactions contribute to phenotypic variance and the difference in mean environment between cohorts.

Accordingly, researchers seeking to identify settings in which modeling interactions is most likely to improve PGS generalizability could employ a two-step approach. First, they could identify and prioritize traits and environmental exposures for which gene-environment interactions contribute substantially to heritability (e.g. *>* 5% of trait heritability). Second, among this subset, they could identify environments whose means differ substantially across cohorts (e.g., by 1 or more standard deviations). When explicitly modeling interactions is infeasible due to computational constraints or other considerations, our results suggest that conducting GWAS in maximally representative environments will help minimize generalizability losses due to interactions. Researchers could also consider subsampling individuals from the discovery cohort to better approximate the environmental distribution of the target populations prior to conducting GWAS, although the potential loss in power from subsampling individuals must be considered. However, without explicitly modeling gene-environment interactions, researchers may be unable to fully overcome generalizability gaps in groups with substantially different environments (e.g., population isolates).

Our results also inform how researchers study complex traits in datasets with multiple ancestries or admixed individuals, an area of growing interest in human genetics (Moorjani *et al*., 2011; Gravel *et al*., 2013; Moreno-Estrada *et al*., 2013; Baharian *et al*., 2016; Mooney *et al*., 2018; Dai *et al*., 2020; Mooney *et al*., 2023). In the past, ancestry categories have been used as proxies for genetic or environmental differences when testing for epistatic or gene-environment interactions (Patel *et al*., 2022; Hou *et al*., 2023; Hu *et al*., 2025; Sun *et al*., 2025). In recent years, this line of work has been misinterpreted as evidence of “ancestry-specific effects”—that is, genetic variants whose effects are purported to differ across ancestry groups (Sun *et al*., 2025). Yet, a focus on “ancestry-specific” biology obscures the underlying mechanism for effect size heterogeneity: ancestry itself does not causally modulate effect sizes. Instead, an observation of “ancestry-specific” effect sizes must be caused by a correlation between ancestry and either epistatic or gene-environment interactions, neither of which can truly be said to be *specific* to a particular ancestry group. In the case of epistatic interactions, common variants are largely shared across ancestries, while rare variants are rare within individual ancestries, making ancestry a weak proxy for epistasis (Biddanda *et al*., 2020; Stolyarova *et al*., 2025; Lewontin, 1972). Similarly, ancestry is also a weak proxy for gene-environment interactions: environments vary widely within ancestry groups and the correlation between ancestry and environment likely differs across cohorts and countries (Fry *et al*., 2017; Tesfaye *et al*., 2024). Moreover, our results suggest that in the context of gene-environment interactions, environmental differentiation may be more relevant to understanding PGS generalizability than genetic differentiation via ancestry (Figure 2). Ultimately, we reiterate that framing effect size heterogeneity in terms of “ancestry-specific” biology collapses the substantial genetic and environmental variation *within* ancestry groups and risks reinforcing essentialist views of human difference (Lewis *et al*., 2022).

Finally, we consider several limitations of our current model. First, our model assumes that there is no direct effect of the environment on the trait—that is, the effect of the environment on the trait is entirely mediated through gene-environment interactions. This parallels earlier models of gene-environment interactions (Dahl *et al*., 2020; Kerin and Marchini, 2020; Pazokitoroudi *et al*., 2024), but for many traits and environments, it is plausible that the environment additionally impacts the trait through avenues that are independent of genetics. Under the alternate model,

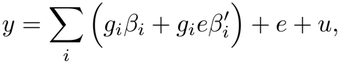

several aspects of our results remain similar. For example, in a scenario where the mean environment differs between groups but the variance is shared, the direct effect of the environment will not have any additional impacts on genetic correlation or PGS generalizability. However, differences in the variance of the environment can generate potentially substantive differences in trait heritability between groups—thereby impacting PGS accuracy, but not necessarily generalizability.

A second assumption we make is that the modeled trait is neutral, such that the effect sizes of variants are independent of their allele frequency. This assumption enables our approach to be tractable for modeling multiple populations; most frequency-dependent models of variant effects are restricted to single-population analyses (Lee *et al*., 2026). The assumption also effectively lower-bounds our results on PGS generalizability, relative to more realistic models of genetic architecture. Complex traits are widely thought to be subject to stabilizing selection (Koch *et al*., 2026; Patel *et al*., 2025; Simons *et al*., 2025; Souaiaia *et al*., 2026; Zhang *et al*., 2026). Recent work has demonstrated that conditional on the effect of a variant, stabilizing selection results in greater allele frequency differentiation across populations relative to neutrality (Durvasula and Lohmueller, 2021; Patel *et al*., 2025; Yair and Coop, 2022). Thus, the assumption of neutrality potentially underestimates the genetic differentiation at causal variants, and consequently, the effects of gene-environment interactions on PGS generalizability. However, given our finding that environmental differentiation is more consequential than genetic differentiation at large sample sizes, these impacts may be modest.

Finally, our model assumes that genotypes and environments are independent within a population. However, population stratification, or gene-environment correlation, is abundant among human complex traits (Berg *et al*., 2019; Hu *et al*., 2025; Price *et al*., 2006, 2010; Sohail *et al*., 2019). In the presence of gene-environment correlations, the expectation of the GWAS estimator becomes

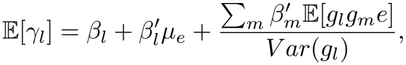

where E[*g*_*l*_*g*_*m*_*e*] captures the covariance between genotypes and environment. If the genotype-environment covariance differs between populations, it could further decrease the correlation between their marginal effect sizes (Blanc and Berg, 2025).

In conclusion, our framework provides a lower bound on the contribution of gene–environment interactions to PGS generalizability. By identifying the features of trait architecture and environmental heterogeneity that most strongly influence generalizability, our results provide a foundation for future efforts to incorporate gene–environment interactions into PGS models. More broadly, this work advances our quantitative understanding of the factors that shape PGS generalizability and highlights the potential value of incorporating environmental variation into quantitative models of complex traits.

## Acknowledgments

We are grateful to Joshua G. Schraiber and Jeffrey P. Spence for helpful comments and to members of the Rohlfs, Kern-Ralph, and Cresko labs at the University of Oregon for their thoughtful feedback on an earlier presentation of this work. Research reported in this publication was supported by the National Institute Of General Medical Sciences of the National Institutes of Health under Award Numbers R25GM152322 (supporting CD); R35GM160467 (awarded to AD); and R35GM159982 (awarded to JAM). The content is solely the responsibility of the authors and does not necessarily represent the official views of the National Institutes of Health.

## Code availability

Code for generating all results can be found at https://github.com/roshnipatel/gxe_generalizability.

## Methods

### Simulation framework

#### Simulating genetic variation and causal effects

To simulate causal variants, we first simulated frequency spectra under a CEU-like demography. Specifically, we simulated trees for 8,000 CEU diploid genomes under the Gutenkunst *et al*. (2009) demographic model using *stdpopsim* (Adrion *et al*., 2020; Lauterbur *et al*., 2023). We then randomly split the simulated dataset into two subsets of 4,000 diploid genomes, and designated one subset to be the discovery cohort. We filtered for variants with a minor allele frequency of at least 0.01 in each subset, and then randomly sampled 10,000 causal variants from the resulting frequency spectra.

We simulated the effects of these causal variants under a frequency-independent architecture. At each causal variant *l*, we drew additive and interaction effects as follows (see Supplement 1.1):

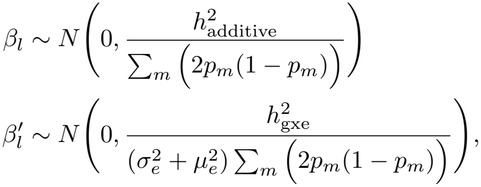

where 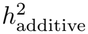 and 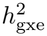 are the heritability contributed by additive genetic effects and gene-environment interactions, and all terms are defined with respect to the discovery cohort. This procedure ensured that we were able to simulate a specific additive and interaction heritability that was calibrated to the discovery cohort. For all results presented, we defined the proportion of gene-environment heritability as 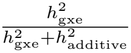.

### Simulating genotypes, environments, and phenotypes

We simulated phenotypes under our generative statistical model:

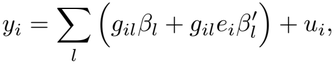

For each individual, we sampled genotypes at causal variants from independent Binomial distributions:

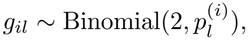

where *g*_*il*_ is the genotype of the *i*th individual at the *l*th variant, and 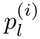 is the frequency of the *l*th variant in the cohort of the *i*th individual. We then drew individual-level environmental effects as follows:

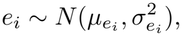

where 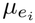 and 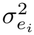 are the mean and variance of the environment in the cohort of the *i*th individual.

We additionally drew individual-level noise as:

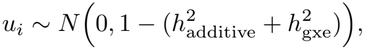

where 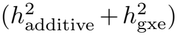 is the total heritability of the trait in the discovery cohort. We simulated the same noise variance in all groups.

### Simulating population differentiation

To understand the relative contributions of genetic and environmental differentiation to the impact of gene-environment interactions on PGS generalizability, we took a different approach to simulating genetic variation and causal effects. Specifically, we simulated a population split under the isolation with migration model implemented in stdpopsim (Adrion *et al*., 2020; Lauterbur *et al*., 2023). We simulated constant population size and a population split ranging between 500 and 4,000 years ago. Averaged across simulation replicates, this corresponded to *F*_*st*_ values approximately ranging between 0.01 and 0.1. Using the resulting coalescent trees, we used the procedure described above to simulate allele frequencies and effect sizes for causal variants, followed by genotypes and phenotypes in both populations.

### Evaluating the impact of gene-environment interactions on genetic analyses

### Correlation between marginal effect sizes

To understand how gene-environment interactions attenuate the correlation between marginal effect sizes estimated from two different cohorts, we considered both infinite and finite sample regimes. To analyze the correlation between marginal effect sizes in the infinite-sample regime, we first simulated causal effects as described above (see *Simulating genetic variation and causal effects*). We then evaluated the equation derived in Supplement 1.3 based on the specified trait architecture and environment parameters. To analyze the correlation between marginal effect sizes in the finite-sample setting, we then simulated marginal effect size estimates as 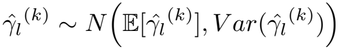 for each variant *l* and in each cohort *k*, where 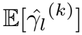 and 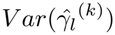 are derived in Supplement 1.2. We conducted 5 simulations per data point and reported the mean ± 2 standard errors, though standard errors were negligible for most analyses here.

#### Generalizability of polygenic scores

To assess PGS generalizability, we first simulated genotypes and phenotypes for 100,000 individuals in each cohort, unless an alternate sample size was specified. At each causal variant, we used simple linear regression to estimate the marginal effect size 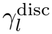from the designated discovery cohort. In each simulated cohort, we then constructed a PGS by summing up the effect sizes estimated from the specified discovery cohort. To evaluate PGS accuracy, we computed the Pearson correlation coefficient (*r*^2^) between the phenotype and the PGS in each simulated cohort. To evaluate PGS generalizability, we computed the *r*^2^ in each group, relative to the *r*^2^ in a held-out set of the discovery cohort. We did not normalize *r*^2^ by cohort heritability (see below) because heritability is expected to be approximately the same in both cohorts under neutrality and constant population size. We conducted 5 simulations per data point for scenarios without population differentation and 20 simulations per data point for scenarios with population differentiation. To characterize PGS generalizability with greater resolution, we performed 100 simulations for results with a fixed sample size of 100,000 individuals. In all cases, we reported the mean ± 2 standard errors.

### Predicting PGS generalizability in the UK Biobank

To predict how unmodeled gene-environment interactions impact real-world cohorts in the context of real-world environments, we used empirical environmental data from groups in the UK Biobank. To construct groups that could plausibly differ in environmental distributions, we defined groups on the basis of self-reported ethnicity, a variable that is linked to social determinants of health (SDOH) (National Academies of Sciences *et al*., 2017). We considered four groups of individuals that had self-reported their ethnicity as White; Chinese; Black or Black British (which we henceforth refer to as “Black British”); and Asian or Asian British (which we henceforth refer to as “Asian British”). We excluded individuals who had self-reported their ethnicity as Mixed or Other due to concerns about overplotting in downstream analyses.

To simulate causal variants, we randomly sampled 10,000 variants from the set of imputed variants with a frequency of at least 0.01 in each group. We then simulated frequency-independent additive and interaction effect sizes as described above. We simulated genotypes for 100,000 individuals in each group using the empirical, group-specific allele frequencies at the simulated causal variants. We simulated phenotypes for these individuals under the statistical model described above by sampling directly from the empirical, group-specific environmental distribution. Specifically, we considered four environmental variables: pack years of smoking, vigorous physical activity (days/week), frequency of drinking alcohol (days/week), and exposure to nitrogen dioxide (micrograms/m^3^). We processed raw environmental variables by centering variables with respect to the discovery cohort and removing missing data (with the exception of smoking, where missing data corresponded to non-smokers, and was imputed with 0).

To simulate GxSmoking interactions for specific traits, we downloaded estimates of additive and GxSmoking interaction heritability for five traits (height, urate, white blood cell count, BMI, and alcohol intake frequency), initially published in Pazokitoroudi *et al*. (2024). For all other gene-environment interactions, we simulated across a range of interaction heritabilities for a trait with a total heritability of 0.3.

To construct PGS, we estimated effects at causal variants in the discovery cohort (for all analyses, the simulated group of self-reported White individuals) using simple linear regression. Given that PGS accuracy can differ as a function of heritability, we additionally computed a normalized measure of PGS accuracy,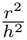, where we defined *h*^2^ in each cohort as the variance in the phenotype minus the simulated error variance, 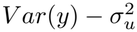. To calculate relative PGS accuracy, we took the ratio of normalized PGS accuracy in each group, relative to the normalized PGS accuracy in a held-out set of the discovery cohort, preventing over-inflation of PGS generalizability estimates. We conducted 100 simulations per data point and reported the mean ± 2 standard errors.

## 1 Supplement

### 1.1 Variance decomposition with gene-environment interactions

We will decompose the phenotypic variance across individuals in order to understand the total variance contributed by interactions. Suppose our generative model for the phenotype *y* in a single individual *i* is:

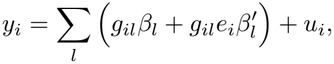

where *g*_*il*_ is the genotype at the *l*th causal variant; *β*_*l*_ is the additive genetic effect of the *l*th variant; *e*_*i*_ is the environmental contribution to the trait, with mean *µ*_*e*_ and variance 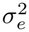 across individuals; 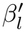 the interaction effect of the *l*th variant; and *u*_*i*_ is the noise, with mean 0 and variance 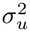across individuals.

We assume genotype values *g*_*il*_ and *g*_*im*_ are independent for *l*≠ *m* and for all individuals *i*. We also assume *g*_*il*_ is independent of *e*_*i*_ and *u*_*i*_ for all individuals *i*, such that there is no gene-environment correlation. Lastly, we assume genotypes are centered, but we do not assume they are standardized; that is, *Var*(*g*_*l*_) = 2*p*_*l*_(1 − *p*_*l*_), where *p*_*l*_ is the allele frequency of the *l*th variant.

To decompose the variance of *y*, we will treat genotypes and environmental effects as random across individuals, and we will initially treat variant effects *β*_*l*_ and 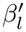 as fixed at each locus.

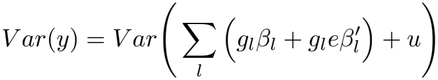

Given the dependence between (1) 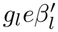and 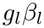, due to shared *g*_*l*_; and (2)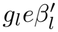 and 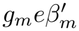, due to shared *e*; we have two cross-covariances to consider:

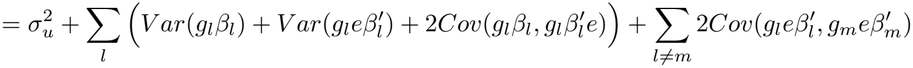

Simplifying each of the variance and covariance terms further, we find that *Cov*(*g*_*l*_*e, g*_*m*_*e*) evaluates to 0 (by assumption) and the remaining terms evaluate to:

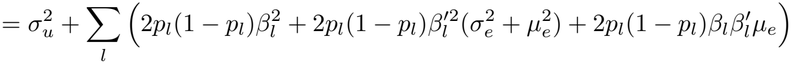

To express the variance of *y* in terms of the distribution of variant effects, we will take a similar approach to others (Bulik-Sullivan *et al*., 2015; Yang *et al*., 2010) and assume that the number of causal variants, *m*, is so large that these sums can be approximated with their expectation. If we assume (1) frequencies and effects are independent across variants; (2) effects of variants are uncorrelated across loci; and (3) that, across loci, the mean additive and interaction effect of variants is 0, we can express the variance of *y* as:

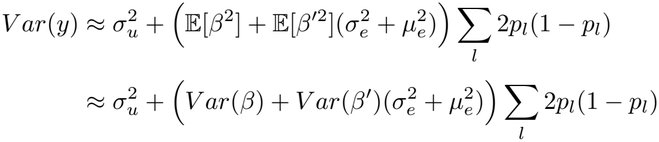

We have thus expressed the variance of the phenotype in terms of 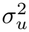, the variance of the noise; 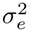, the variance of the environment; *µ*_*e*_, the mean of the environment; *p*_*l*_, the frequencies at causal variants; and *Var*(*β*) and *Var*(*β*^*′*^), the variance of causal variant effects across loci. The additional heritability that gene-environment interactions contribute to the trait is 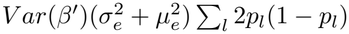.

### 1.2 Expectation and variance of marginal effect sizes

We will next derive the expectation and variance of *γ*_*l*_, the marginal effect size of the *l*th variant estimated using the standard additive genetic model *y*_*i*_ ∼ *g*_*il*_*γ*_*l*_. The expectation of the estimate for *γ*_*l*_ is given by:

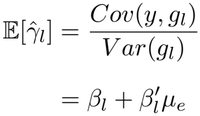

where *µ*_*e*_ is the mean environmental contribution in the dataset. Given an unbiased estimator, we can denote the variance of the estimate for *γ*_*l*_ as the variance of the estimation error, *ϵ*_*l*_:

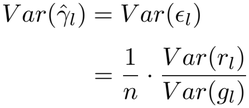

where *r*_*l*_ is the residual of the regression of *y*_*i*_ on *g*_*il*_ and *n* is the GWAS sample size. If we assume that genotypes are centered, we can decompose *Var*(*r*_*l*_) further:

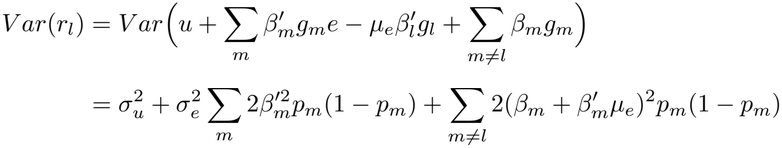

Then, we have:

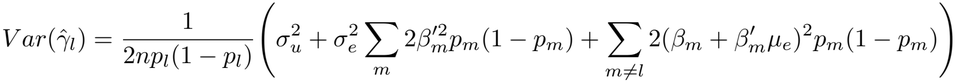

### 1.3 Correlation between marginal effect sizes

Next, we will derive the infinite-sample limit for the correlation between the vector of marginal effect sizes estimated from two groups *j* and *k* (often considered the genetic correlation):

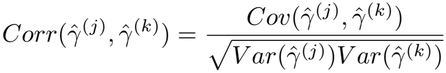

In each group, we can write the vector of estimated marginal effect sizes as the sum of a vector of true marginal effect sizes and a vector of estimation errors: 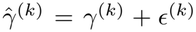. If we assume that the estimation errors are independent of the true effect sizes and uncorrelated between groups, the covariance between estimated effect sizes simplifies to the covariance between the true effect sizes:

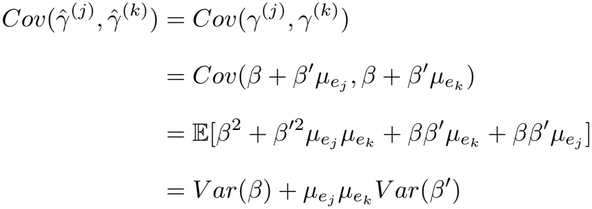

We can similarly decompose the variance of estimated marginal effect sizes for group *k*.

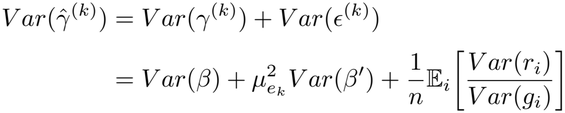

Taking the limit as *n* → ∞, the variance of the estimation error, *Var*(*ϵ*^(*k*)^), approaches zero:

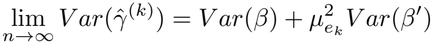

Therefore, we can represent the infinite-sample correlation between marginal effect size estimates in two groups as a function of their environmental means, 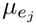and 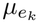, as well as the additive and interaction effect distributions, *Var*(*β*) and *Var*(*β*^*′*^):

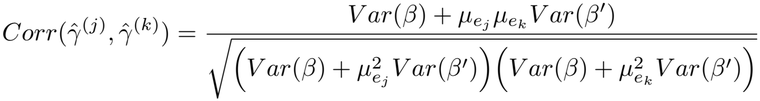

### 1.4 Mean squared difference between marginal effect sizes

To understand the magnitude of difference between marginal effect sizes estimated from two groups, we next derive the infinite-sample limit for the mean squared difference between 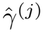 and 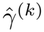, the effect sizes estimated from groups *j* and *k* respectively.

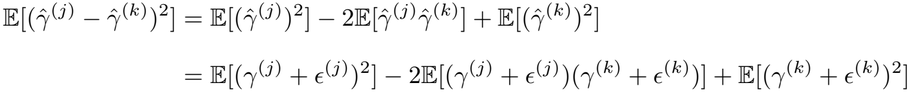

E[*ϵ*^(*j*)^] and E[*ϵ*^(*k*)^] are assumed to be 0, and in large samples, E[(*ϵ*^(*j*)^)^2^] and E[(*ϵ*^(*k*)^)^2^] approach zero. Thus, the mean squared difference between marginal effect sizes estimated from two different groups depends strictly on the difference in their environmental means and the distribution of interaction effects:

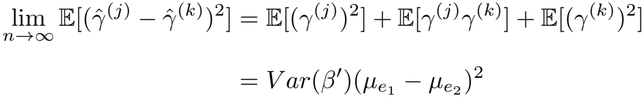

### 1.5 Generalizability of polygenic scores

Finally, we will derive the accuracy of 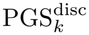, the polygenic score in group *k* using marginal effect sizes estimated from the discovery cohort.

#### 1.5.1 Variance of polygenic scores

First, we will approximate the variance of 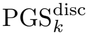:

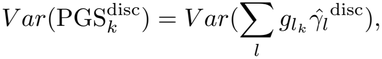

where 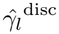are the variant effect sizes estimated from the discovery cohort, which has mean environment 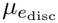and variance 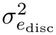. As before, 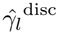 can be decomposed as the sum of the true parameter, 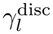, and the estimation error, 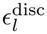. Assuming 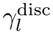 is independent of 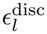, we have:

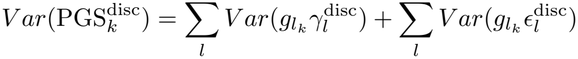

Taking the limit as *n* → ∞, the variance of the estimation error, 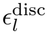, approaches 0.

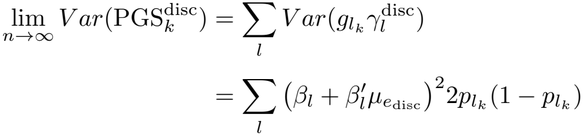

Again, assuming that the number of causal variants, *m*, is so large that sums can be approximated with their expectation, and that the mean effect of variants across loci is 0,

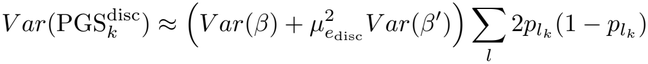

#### 1.5.2 Covariance between phenotypes and polygenic scores

Next, we will derive the covariance between the polygenic score and the true phenotype in group *k*:

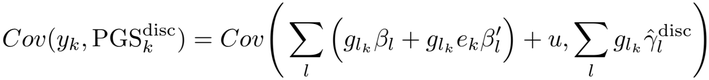

As above, if we assume that estimation errors *ϵ*_*l*_ have a mean of 0 and are independent of the true effect sizes *γ*_*l*_,

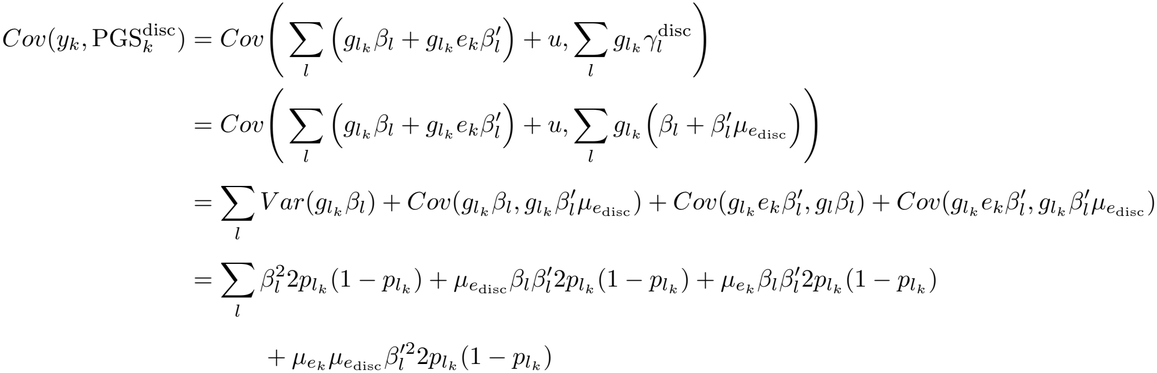

Assuming that the number of causal variants, *m*, is so large that sums can be approximated with their expectation,

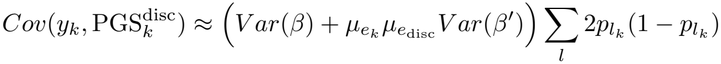

#### 1.5.3 Polygenic score accuracy

Finally, we can express the accuracy of the polygenic score as its correlation with the true phenotype:

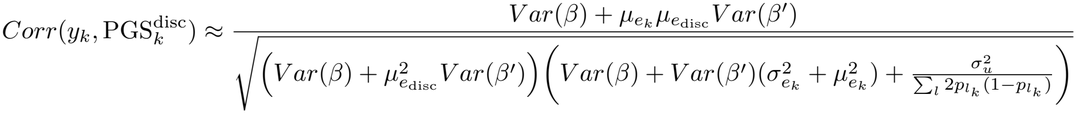

## 2 Supplementary Tables

**Table S1:**
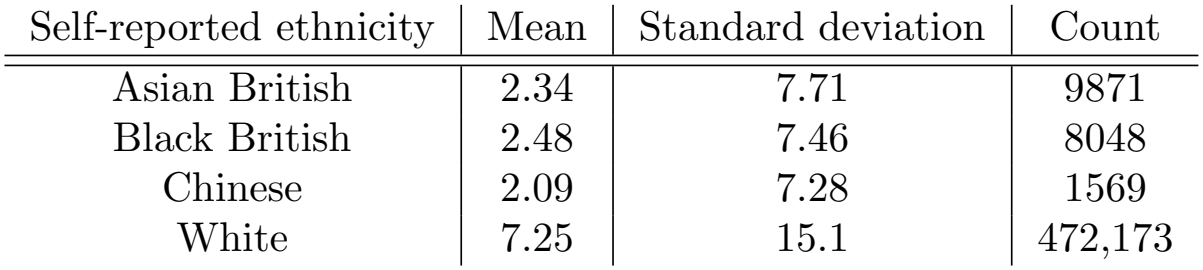
Distribution of pack years of smoking in four groups defined by self-reported ethnicity in the UK Biobank. Missing data, corresponding to non-smokers, was imputed with 0.

## 3 Supplementary Figures

**Figure S1:**
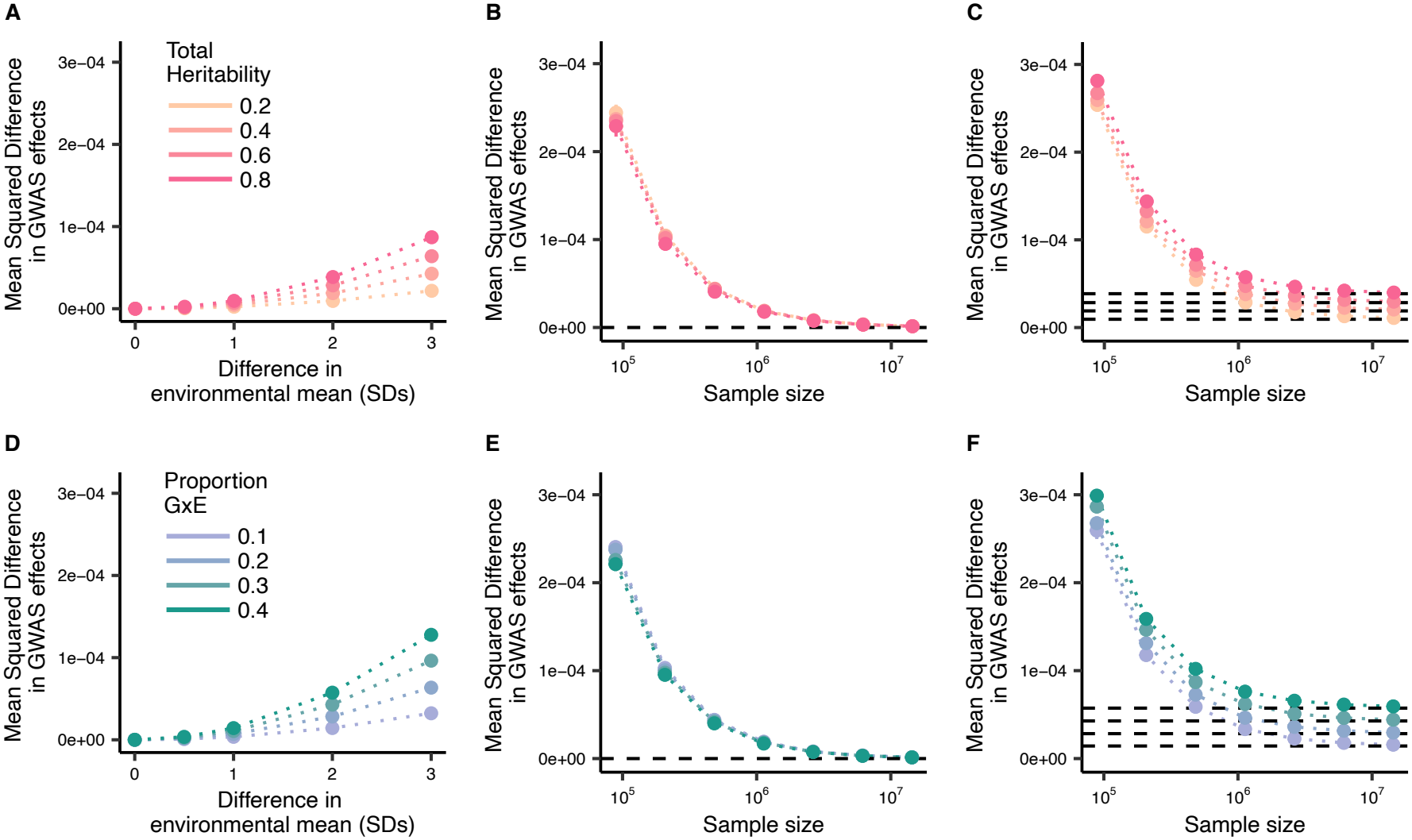
Mean squared difference in marginal effect sizes as a function of gene-environment interactions. Simulated mean squared difference between marginal effect sizes estimated from two cohorts, as a function of total trait heritability (**A-C**) and the proportion of gene-environment interaction heritability (**D-F**). Panels **A** and **D** reflect limiting behavior under infinite sample sizes. Panels **B** and **E** are simulated with no difference in mean environment, and panels **C** and **F** are simulated with a difference in mean environment of 2 standard deviations.

**Figure S2:**
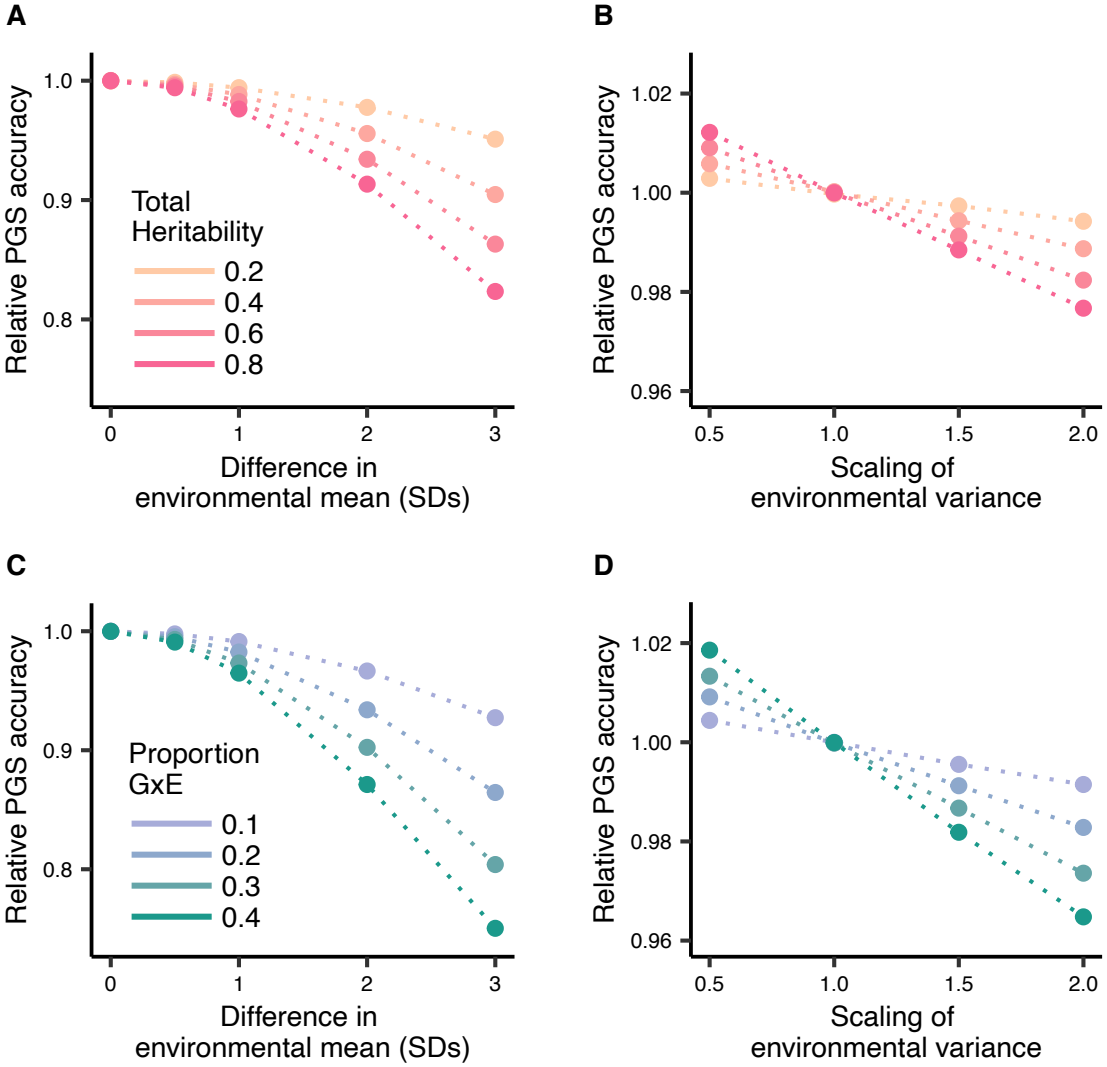
PGS generalizability as a function of gene-environment interactions. Simulated PGS accuracy in non-discovery cohort, relative to the accuracy in discovery cohort as a function of differences in mean (**A, C**) and variance (**B, D**) of environmental distributions.

**Figure S3:**
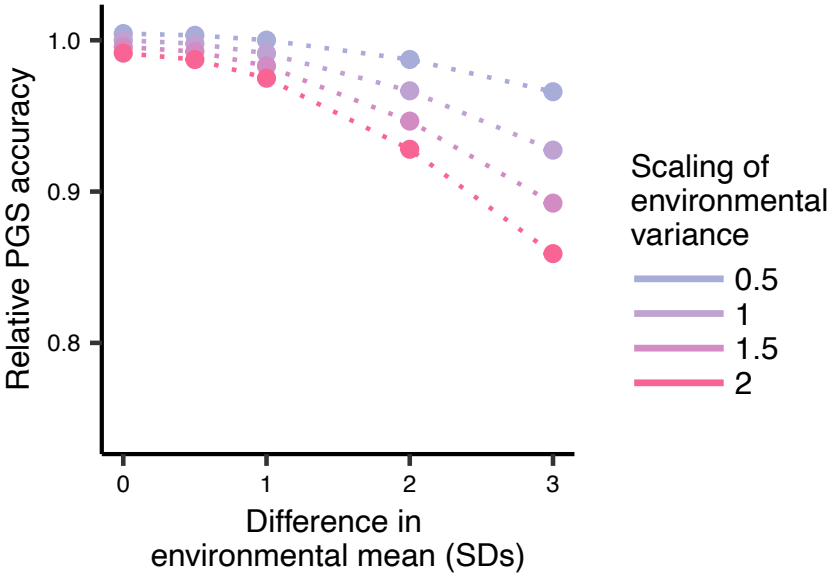
Interaction between mean and variance. Simulated PGS accuracy in non-discovery cohort, relative to the accuracy in discovery cohort for a trait with a heritability of 0.3 where 10% of variance is attributable to gene-environment interactions.

**Figure S4:**
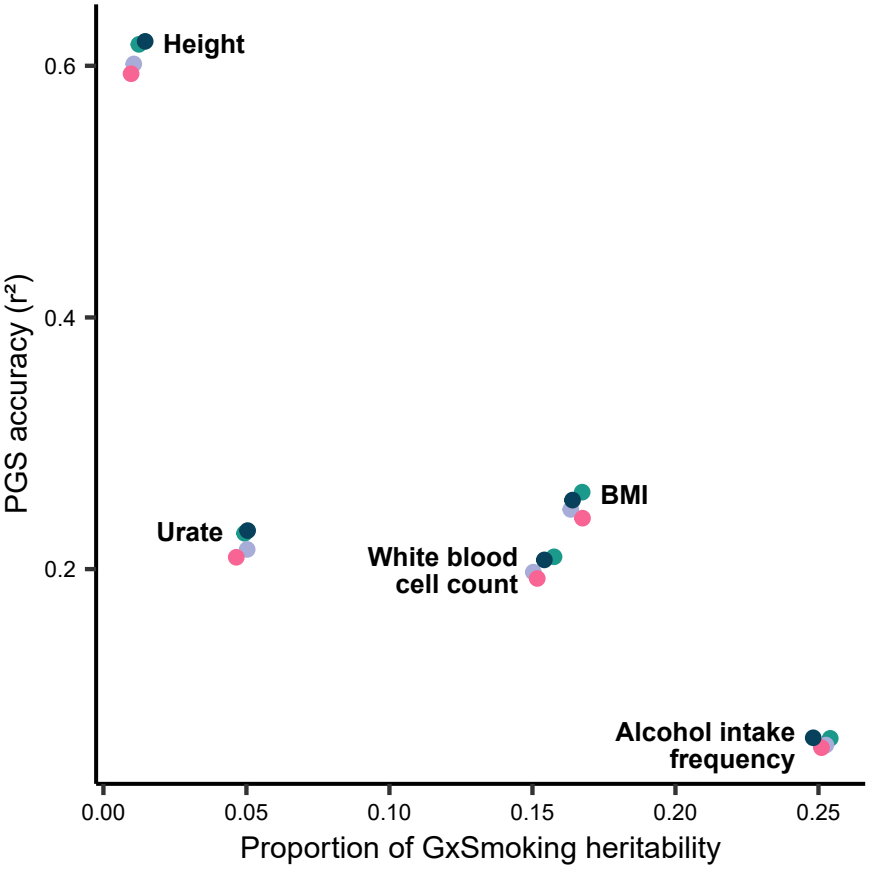
Predicted contribution of gene-by-smoking interactions to raw PGS accuracy. Accuracy of a simulated PGS constructed using effect size estimates obtained from a held-out group of self-reported White individuals. Estimates of additive and interaction heritability for each trait are obtained from Pazokitoroudi *et al*. (2024).

## Notes

### Competing Interest Statement

The authors have declared no competing interest.

